# Yanny or Laurel? Cortical encoding predicts perceptual bias in the viral auditory illusion better than extended high-frequency hearing

**DOI:** 10.64898/2026.12.15.774188

**Authors:** Jack R. Stirn, Rose Rizzi, Gavin M. Bidelman

## Abstract

In May of 2018, the Yanny/Laurel auditory illusion became a viral internet phenomenon. Despite an identical acoustic signal, some listeners rigidly perceived the utterance to be “Yanny” or “Laurel”, while others experienced both categories and could switch between the two percepts. Here, we examined several factors that could underly this bistable perceptual illusion including the influence of extended high frequency hearing, age, musical training, and a neural basis. We recorded event-related potentials (ERPs) in young, normal-hearing listeners to a continuum of speech tokens ranging from Laurel-like to more Yanny-like percept. Listeners reported their perception along a visual analog scale. We calculated listeners’ categorical boundary, indicating when their perception slipped from a Laurel to Yanny percept. We analyzed the amplitude and latency characteristics of both early (P2; 250 ms) and late (“P3”; 400 ms) waves of the ERPs. Behaviorally, we found categorical boundaries varied across listeners, aligning with the original reports of the auditory illusion. Neither extended high-frequency (EHF) audiometric thresholds, age, nor years of music training predicted a Laurel vs. Yanny preference. Neurally, we found categorical boundary predicted amplitude of the early auditory P2 wave; listeners who favored Laurel percepts over a broader range of the stimulus continuum had larger amplitude responses. In contrast, a later “P3-like” deflection scaled with listeners’ speed of labeling, indicating decision-related processing and the perceptual commitment to one or the other percept. Neither EHFs nor age predicted ERP measures, suggesting high frequency audibility does not drive the bistable Laurel-Yanny percept as often assumed. We conclude perception of the Yanny-Laurel phenomenon is not due to age, high-frequency audibility, or musicality of the listener. Perceptual stability and which category a listener favors in a bistable auditory speech illusion are predicted by the magnitude by which sounds are encoded in early cortical brain activity.

## 1. Introduction

First arising as a viral internet phenomenon in May of 2018, the *Yanny/Laurel* auditory illusion provided a striking demonstration of auditory perceptual ambiguity in speech (Pressnitzer et al., 2018; Salam & Victor, 2018). Although listeners were presented the same acoustic speech signal, some consistently perceived “Yanny,” others “Laurel.” Many listeners even experienced bi-stable perception and either heard both percepts simultaneous or could switch between the two and perceive either sound category. The Yanny/Laurel phenomenon can be considered among the broad class of auditory perceptual illusions that reveal how the brain interprets an otherwise identical sound input (Riecke et al., 2009).

Speech perception requires listeners to transform varying acoustic cues into discrete phonetic neural categories. This process allows for efficient mapping of variant speech signals onto established linguistic representations. Under conditions of ambiguity, however, identical sensory input can give rise to different percepts (Bidelman et al., 2019; Sterzer et al., 2009). For example, some auditory stimuli have bistable percepts, meaning that the same stimulus can be perceived differently across repeated trials. Much prior work on auditory bistability examines percepts in auditory streaming tasks, where ambiguity can lead to listeners switching between hearing one or two streams over a period of time (Billig et al., 2018; Canales-Johnson et al., 2020; Higgins et al., 2020; Pressnitzer & Hupé, 2006; Sterzer et al., 2009). The *Yanny/Laurel* auditory illusion provides yet another example of bistability in speech perception, where listeners’ hearing of the same auditory stimulus can switch back and forth from one category to the other across repeated presentations (Franklin, 2021).

Several empirical studies on the illusion have attempted to uncover its acoustic and/or hearing basis and determine why some listeners show more dominance for hearing one versus the other category label. Acoustic analyses suggest the illusion’s ambiguity arises from competing spectral information. High-frequency acoustic energy (>4000 Hz) favors perception of “Yanny” while lower-frequencies supports perception of “Laurel” (Leemann et al., 2022; Pressnitzer et al., 2018) (see also, Fig. 1). However, perception seems to also vary across listener demographics and audio reproduction source (i.e., quality of the transducer). Younger listeners, females, and laptop users report a greater proportion of “Yanny” responses (Leemann et al., 2022). Kondo and Pressnitzer (2026) also showed that listeners who were more sensitive to auditory stimuli categorized a Yanny-Laurel continuum more sharply using a two alternative forced choice (2AFC) task. On average, younger and female adults tend to have more acute auditory thresholds than their older and male counterparts (Humes, 2023; McFadden, 1998).

**Figure 1.**
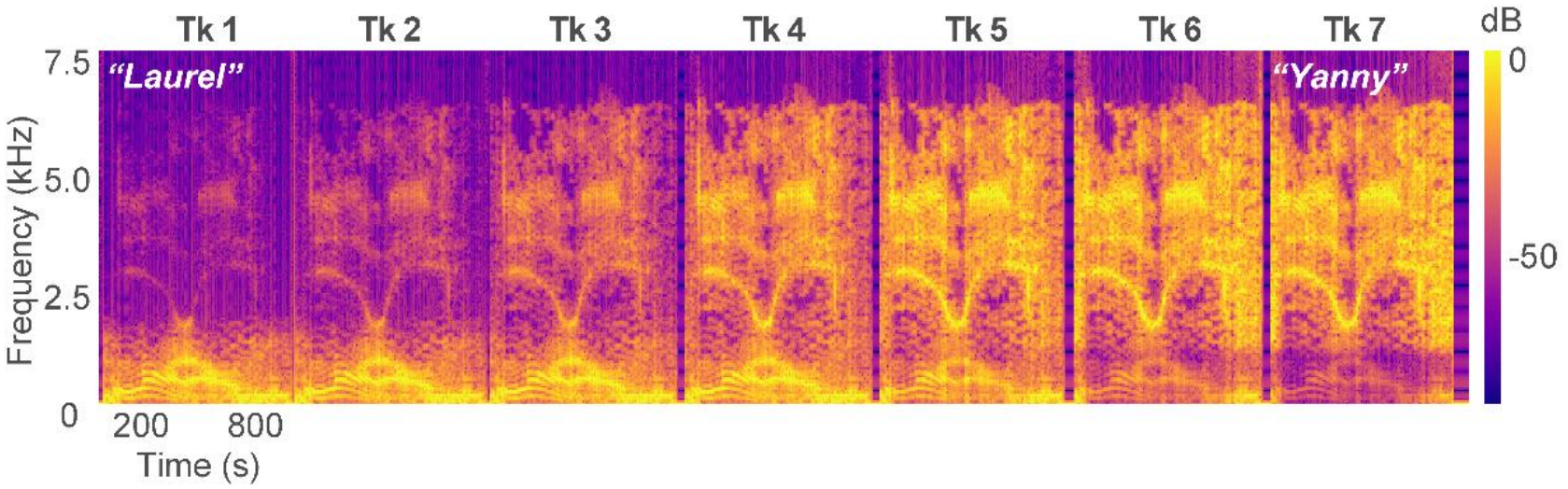
Stimulus spectrograms of the *Yanny/Laurel* illusion continuum. Speech stimuli were adapted from Bosker (2018) (Bosker, 2018). Note the relative salience of acoustic energy > 4000 Hz between continuum endpoints (Tk. 1 vs. Tk 7).

This raises the possibility that the direction of perception in the Laurel/Yanny continuum is at least partially due to audibility of high-frequency spectral information (which would favor hearing “Yanny”). However, Pressnitzer et al. (2018) found L1 English speakers were more likely to report “Laurel” than L1 French speakers and that more extended music training was associated with increased “Laurel” reports. In addition to effects of musical training on *Yanny/Laurel* perception, listeners who report hearing “Laurel” are also more susceptible to the speech-to-song illusion (Kathios et al., 2025). This suggests that listener demographics also play a role in the perceptual illusion and might interact with stimulus acoustics to bias a perception in the *Yanny/Laurel* illusion.

Bosker (2018) developed a unique paradigm to further investigate the perceptual factors driving Yanny and Laurel. Listeners heard stimuli along a continuum emphasizing low frequency (more “Laurel”-like) to high frequency (more “Yanny”-like) content and were asked to categorize the sounds in a 2AFC task. They also employed a manipulation to investigate context effects of hearing Laurel vs. Yanny where a male speaker, stating a telephone number, preceded the stimulus which was either high- or low-pass filtered. On average, listeners categorized tokens with greater high frequency energy as “Yanny” and with greater low frequency energy as “Laurel”. Interestingly, listeners were more likely to categorize a sound as “Yanny” when it was preceded by a low-passed telephone number and as “Laurel” when it was preceded by a high-passed telephone number. This suggests perception of the speech tokens was affected by spectral contrast. Similar context-dependent “contrast effects” have been reported in perceptual studies on auditory streaming (Alain et al., 2023; Snyder et al., 2009) and speech phoneme categorization (Gavin M. Bidelman et al., 2021; Ganong, 1980; Pitt, 1995). These studies reveal prior stimulus context can bias a listener’s later category decisions and potentially in the opposite way of what was heard immediately before (Alain et al., 2023). Together, these findings demonstrate that perception of the illusion is not solely determined by the acoustic stimulus itself but depends on a perceptual interpretation of the individual.

What remains unclear is the role of hearing acuity on perception of a Yanny-Laurel stimuli. Not routinely measured in clinical audiology, extended high-frequency (EHF; >8 kHz) hearing provides fine spectral detail that enhances speech intelligibility and contributes to the perception of speech in complex listening environments, even among listeners with clinically normal hearing (Badri et al., 2011; Hunter et al., 2020; Monson et al., 2019; Motlagh Zadeh et al., 2019). Furthermore, individual differences in EHF sensitivity predict speech perception abilities beyond what is captured by conventional audiometric thresholds (Motlagh Zadeh et al., 2019). Though, Leemann et al. (2022) found that hearing ability did not predict perception of “Yanny” vs. “Laurel”, EHF hearing was not measured in that study. To our knowledge, high-frequency hearing sensitivity (i.e., EHF thresholds) has never been measured in any report on the Laurel-Yanny phenomena. Thus, it remains unclear whether access to higher spectral information (as also implied by headphone quality effects; (Leemann et al., 2022)) might predict perception of the illusion and lead to more “Yanny” bias) or whether it is a true perceptual correlate not explained by mere stimulus acoustics or audibility.

One way to address this question is to assess whether auditory brain activity to *Yanny/Laurel* stimuli corresponds with listeners’ unique perceptual experience. However, the neural mechanisms underlying variable perception of the *Yanny/Laurel* illusion remain unknown. One previous EEG study examined perceptual reversals in the illusion with auditory late positive complex (aLPC), auditory response negativity (aRN), and mismatch negativity (MMN) potentials (Franklin, 2021). However, none of these neural signatures were related to perceptual reports. Another study examined whether P300 amplitude and latency differed between groups favoring “Yanny” vs. “Laurel” percepts (Şahin et al., 2025). Although there were no group differences, they found that among “Laurel” perceivers, P300 latency was negatively associated with spectral-temporally modulated ripple test (SMRT) scores, suggesting an interaction between low-level auditory processing and higher-level cognitive processing (P300) in driving the percept. However, Şahin et al. (2025) used an oddball task with unrelated “da”/”ba” syllables to evoked the P300 so little can be concluded regarding the neural correlates of the actual *Yanny/Laurel* stimuli. Other potentially earlier auditory neural components (G. M. Bidelman et al., 2013) may be more directly related to categorization of the illusion when recorded during the active perception of *Yanny/Laurel* speech sounds.

During speech categorization, listeners have access to gradient within-category acoustic information as well as category-distinguishing cues (Clayards et al., 2008; Kapnoula et al., 2017; McMurray, 2022; McMurray et al., 2008; David B. Pisoni & Jeffrey Tash, 1974). Evidence from auditory event-related brain potentials (ERPs) have shown that while acoustic information is represented through most of the time course of the ERP (Sarrett et al., 2020; Toscano et al., 2010), speech categories are fully-formed ∼150-250 ms after sound onset—by the auditory P2 wave (Gavin M. Bidelman et al., 2013). Unlike earlier neural responses that reflect primarily exogenous acoustic information, the auditory P2 mirrors phonetic category structure (Gavin M. Bidelman et al., 2013), and is sensitive to individual differences in speech identification (Bidelman & Walker, 2019; Rose Rizzi & Gavin M. Bidelman, 2024) and sound-to-label learning (MacLean et al., 2024; Mankel et al., 2022). The P2 is generated in the auditory cortices within the supratemporal temporal plane (Picton et al., 1999) and is thought to reflect an early stage of auditory perceptual processing before decision mechanisms (Crowley & Colrain, 2004; Mahmud et al., 2021). Thus, the emergence of *Yanny/Laurel* correlates as early as the P2 (<250 ms) would provide evidence that the categorical perception of *Yanny/Laurel* illusion is driven by auditory “object formation” (Alain & Arnott, 2000) and sensory-perceptual representations for speech (Gavin M. Bidelman et al., 2013; Tremblay et al., 2001).

Here, we aimed to identify the neural correlates of the *Yanny/Laurel* illusion via recordings of electrophysiological brain activity. We recorded ERPs to a continuum of words changing in acoustics from “Laurel” to “Yanny” (Bosker, 2018) while listeners reported their percepts using a visual analog scale (VAS). The VAS design allowed for continuous and find-grained measurement of listeners’ behavioral reports. We quantified the auditory ERPs and assessed their relations to listeners’ categorical boundary along the continuum. We further characterized the effects of EHF hearing on *Yanny/Laurel* stimuli to evaluate the unresolved question of whether high-frequency hearing influences the illusion (cf. Leemann et al., 2022). This work provides the first investigation of the relationship between perception of *Yanny/Laurel*, EHF hearing, and cortical EEG responses.

## 2. Methods

### 2.1. Participants

Our sample included N=21 English-speaking young adults (ages 18–41; mean ± SD 23.15 ± 5.51; 16 female) with 16.5 ± 2.7 years of education and 9.6 ± 7.15 years of self-reported formal music training. Participants all had clinically normal hearing (≤25 dB HL: 250-8000 Hz) except for one participant who was excluded due to pure tone average threshold outside the normal range. Participants were mostly right-handed (75 ± 32%; Edinburgh Handedness Inventory; Oldfield, 1971). All participants provided written informed consent in accordance with a protocol approved by the Institutional Review Board at Indiana University and were paid $15 an hour for their time.

### 2.2 Stimuli and Tasks

For a more complete assessment of hearing ability and to test whether the *Yanny/Laurel* illusion is due differences in high-frequency hearing (cf. Leemann et al., 2022), we also measured audiometric thresholds via air conduction for standard octave frequencies (0.25 – 8 kHz) and for extended high frequency thresholds (EHFs) at 10 and 12.5 kHz. EHFs were measured using circumaural headphones (Sennheiser HDA 200, Wedemark, Germany) specialized for high-frequency audiometry presented through a GSI AudioStar Pro audiometer (Grason-Stadler, Eden Prairie MN) (Hunter et al., 1996). Thresholds were averaged across EHF frequencies and both ears.

For the EEG experiment, listeners labelled stimuli consisting of 7 synthetic speech tokens along a Laurel-Yanny continuum obtained from Bosker (2018) (**Fig. 1**). Bosker (2018) extracted the original stimulus from the 2018 Twitter video (CloeCouture, 2018). This clip was then bandpass filtered to selectively amplify frequencies to generate a continuum emphasizing lower to higher frequency content, resulting in a perceived “Laurel” - “Yanny” continuum across 7 equidistant steps. The tokens were presented in random order with an interstimulus interval of 1000 ms across 2-3 blocks to obtain a total of 150 presentations per stimulus (1050 in total). Tokens were presented at 75 dB SPL binaurally over shielded ER-2 insert headphones with a flat frequency response extending to ∼10 kHz (Etymotic Research; Elk Grove Village, IL). Participants used a visual analog scale (VAS) with endpoints labeled “Laurel” and “Yanny” to report their percept (Rose Rizzi & Gavin M. Bidelman, 2024). Use of the entire scale was encouraged.

### 2.3. Behavioral data analysis

To analyze the behavioral responses, we computed each participant’s psychometric identification functions using the *psignifit* toolbox in MATLAB (Schütt et al., 2016). We computed the estimated perceptual threshold (i.e., sigmoid inflection point; see Fig. 2A) where listeners flipped from hearing one percept (“Laurel”) to the other (“Yanny”). A higher threshold indicates a more stable perception of “Laurel” (less likely to respond “Yanny” farther down the continuum). Threshold estimates >7 indicate the listener’s average VAS responses for all tokens never extended beyond the midpoint of the scale, indicating they favored “Laurel” across all stimuli. Behavioral speech labeling speeds (i.e., reaction times, RTs) were computed as the trimmed mean response latency for each token per condition. RTs outside 250–3000 ms were deemed lapses of attention or fast guesses and were excluded.

**Figure 2.**
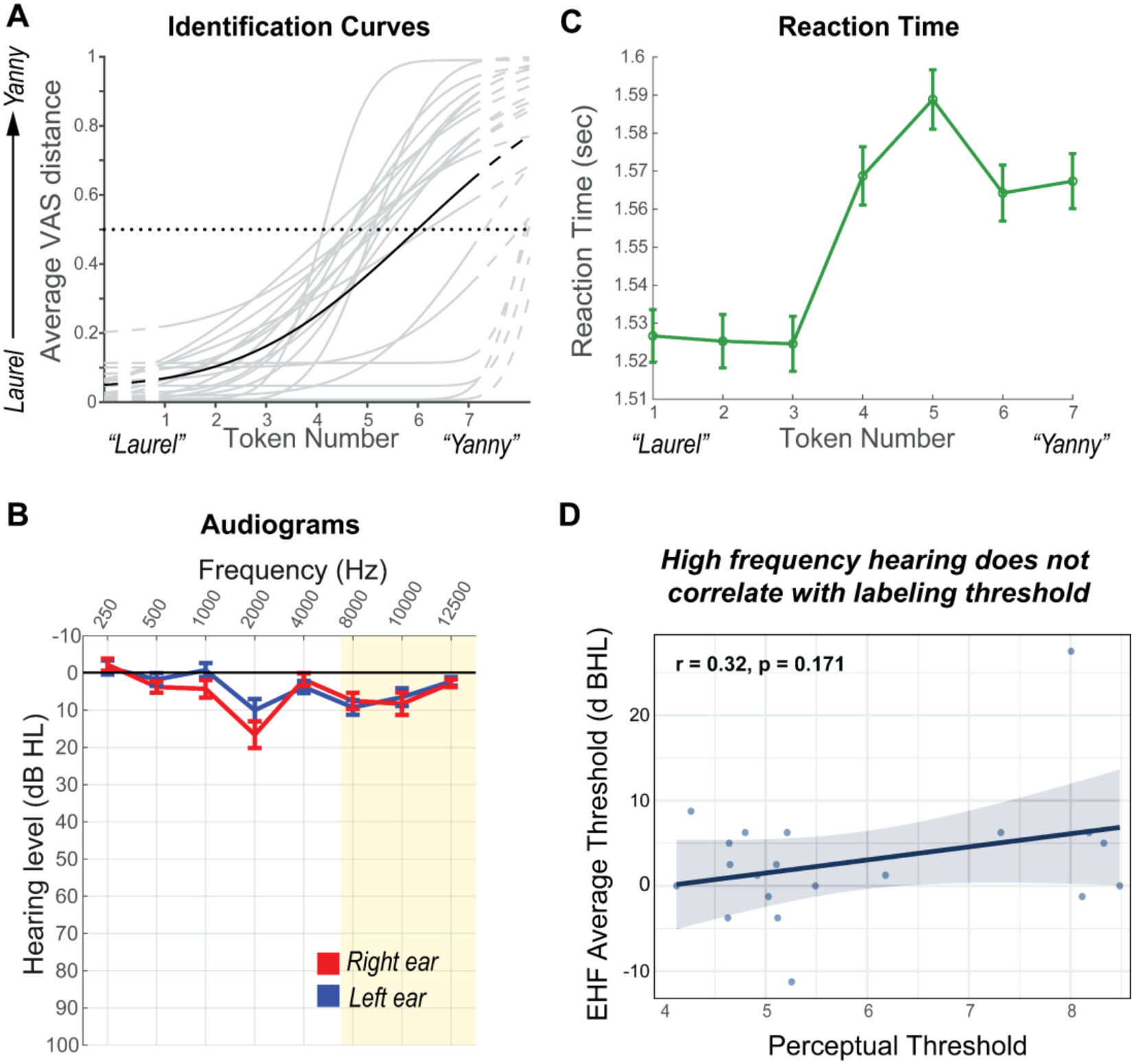
(**A**) Identification curves for individual listeners (gray traces) and grand average Laurel-Yanny responses (black traces). Endpoints of scale: 0 = “Laurel”, 1 = “Yanny”. Straight dotted line shows mid-point of the VAS response scale corresponding to the perceptual “flipping threshold”. Some listeners did not reach average labeling crossing 50% (dotted line) thus their threshold was estimated beyond the continuum (dashed lines for individual curves). (**B**) Average audiometric thresholds including EHFs (shaded in yellow). (**C**) Average reaction times across the continuum. RTs were longest near token 5 but were generally later for tokens further along the continuum. (**D**) EHF thresholds did not correlate with listeners’ perceptual labeling in the *Yanny/Laurel* illusion. Error bars/shading = ±1 s.e.m.

### 2.4. EEG recording and data processing

We recorded high density EEG using 64-channel Ag/AgCl electrodes located at 10–10 positions on the scalp (Oostenveld & Praamstra, 2001). We used Neuroscan Curry 9 software and SynAmps RT Amplifiers (Compumedics Neuroscan, Charlotte, NC) to digitize recordings at 500 Hz. Data preprocessing was performed in BESA Research 7.1 (BESA, GmbH). During recording, the EEG was referenced to an electrode located 1 cm behind Cz. Recordings were later re-referenced to a common average reference offline. Electrodes on the outer canthi of the eyes and the superior and inferior orbit recorded eye movements. We used principal component analysis to spatially correct ocular artifacts (Lins et al., 1993; Picton et al., 2000; Wallstrom et al., 2004). Additional epochs > 150 μV were also rejected as artifacts. EEGs were then bandpass filtered from 1-30 Hz (zero-phase filters, 48 dB/octave slope). After filtering, recordings were epoched (− 200–1000 ms), baselined, and ensemble averaged across trials to generate cortical ERPs for each Laurel-Yanny token.

### 2.5 ERP Analysis

ERPs were first quantified at the FCz electrode where neural effects of auditory speech categorization are most prominent on the scalp (Bidelman & Walker, 2017; Rizzi et al., 2027). ERP peak latency and amplitude were quantified in the time window of the P2 (220–370 ms). This window was based on visual inspection of grand average waveforms. We chose to analyze the P2 peak because it occurs in the time course of the ERP when speech categories fully emerge in auditory brain responses and is considered a marker of auditory-perceptual processing (Gavin M. Bidelman et al., 2013; Rizzi et al., 2027). Examination of the ERP scalp topography revealed a further late, right-lateralized frontal wave in the 350-450 ms latency window that scaled monotonically with Laurel-Yanny stimuli (see Fig. 4). A similar “P3” wave has been observed during speech categorization tasks. (Bidelman & Alain, 2015b; G. M. Bidelman et al., 2020; G. M. Bidelman et al., 2013) and is thought to reflect perceptual biasing and/or decision-related processing following stimulus encoding (Carter et al., 2022). We quantified this late wave defection at the F4 electrode as the mean voltage in the 350-450 ms time window.

### 2.6. Statistical analysis

We used linear mixed-model ANOVAs (R; lme4 package; version 1.1–31) with random intercepts for subjects to test differences in outcome variables (threshold, RT, ERP peak amplitude/latency) (Bates et al., 2015). Full model details are reported in the text where appropriate. Multiple comparisons were corrected using Tukey-adjusted contrasts with an overall significance level of α = 0.05. Effect sizes are reported as partial eta squared (*η^2^*). Degrees of freedom were calculated using Satterthwaite’s method.

## 3. Results

### 3.1 Behavior

We first confirmed category labeling from VAS responses varied across listeners, and thus showed individual differences in perception of the Laurel-Yanny speech continuum. **Fig. 2A** shows speech labeling identification curves estimated from VAS response distributions. Along the abscissa, Token 1 is most like “Laurel” while Token 7 is most like “Yanny.” Along the ordinate, a measurement of 0 indicates a response at the end of the scale with the “Laurel” label while a mouse click at 1 denotes a response at the end labelled “Yanny.” In general, listeners’ perception abruptly changed from hearing “Laurel” to “Yanny” along the continuum, though the location of this perceptual flip varied across individuals.

**Fig. 2C** shows reaction times across stimuli. Using a linear mixed model with a random intercept for subject [RT ∼ stimulus + (1|sub)], we found a main effect of stimulus on RT speeds [*F*(1,114) = 5.02, *p* = 0.0001, *η*^2^ = 0.21]. Participants took longer to label speech tokens near the Token 5. Slowing of the RT near the midpoint of the continuum further suggesting this was the token with the most ambiguous identity (D. B. Pisoni & J. Tash, 1974).

Next, we used a linear regression to investigate whether perceptual flipping in the *Yanny/Laurel* illusion is predicted by demographic variables (i.e., perceptual threshold ∼ EHF + music + age). Neither EHF thresholds, age, nor years of music training predicted perceptual thresholds (*p*s > 0.092). We hypothesized that high frequency hearing would correlate with listeners’ perceptual labeling thresholds due to low- vs. high-frequency content distinguishing the continuum’s endpoints. However, EHFs did not correlate with responses (**Fig. 2D**), suggesting high-frequency audibility does not drive perceptual favoring of Laurel vs. Yanny percepts.

We also analyzed how participants’ response patterns changed during a single block or across early vs. late blocks of the task. This allowed us to assess whether their category boundaries shifted during blocks or across blocks. We averaged participants’ VAS responses for each token separately from block 1 and block 3. We used a linear mixed model to estimate effects of timing accounting for stimulus on response distance with a random intercept for subjects [response ∼ timing + stim + (1|sub)]. Listeners’ labeling responses occurred slightly further along the scale (closer to “Yanny”) in later blocks of the task [*F*(1, 14063) = 46.48, *p* < 0.0001, *η*^2^=0.00329]. We also averaged participants’ responses separately from the 1st and 2nd half splits of each block. Similarly, listeners’ response occurred slightly further along the VAS scale later into each block [*F*(1, 21168) = 122.12, *p* < 0.0001, *η*^2^=2.2e-16]. The near-zero effect sizes suggests the practical significance of these timing effects is negligible. Thus, although there was a tendency for listeners to shift responses more toward the Yanny side of the scale across blocks, listeners’ perceptions were relatively stable across the duration of the experiment.

### 3.2 Evoked potentials (ERPs)

**Fig. 3** shows grand average ERPs across the scalp at 10-10 electrode locations (Oostenveld & Praamstra, 2001). Strong modulations were observed from Laurel to Yanny stimuli in the latency of the auditory P2 wave (∼250 ms) followed by an apparent “P3” wave (350-450 ms) (▾). Both deflections have been observed in speech sound categorization tasks (G. M. Bidelman et al., 2020).

**Figure 3.**
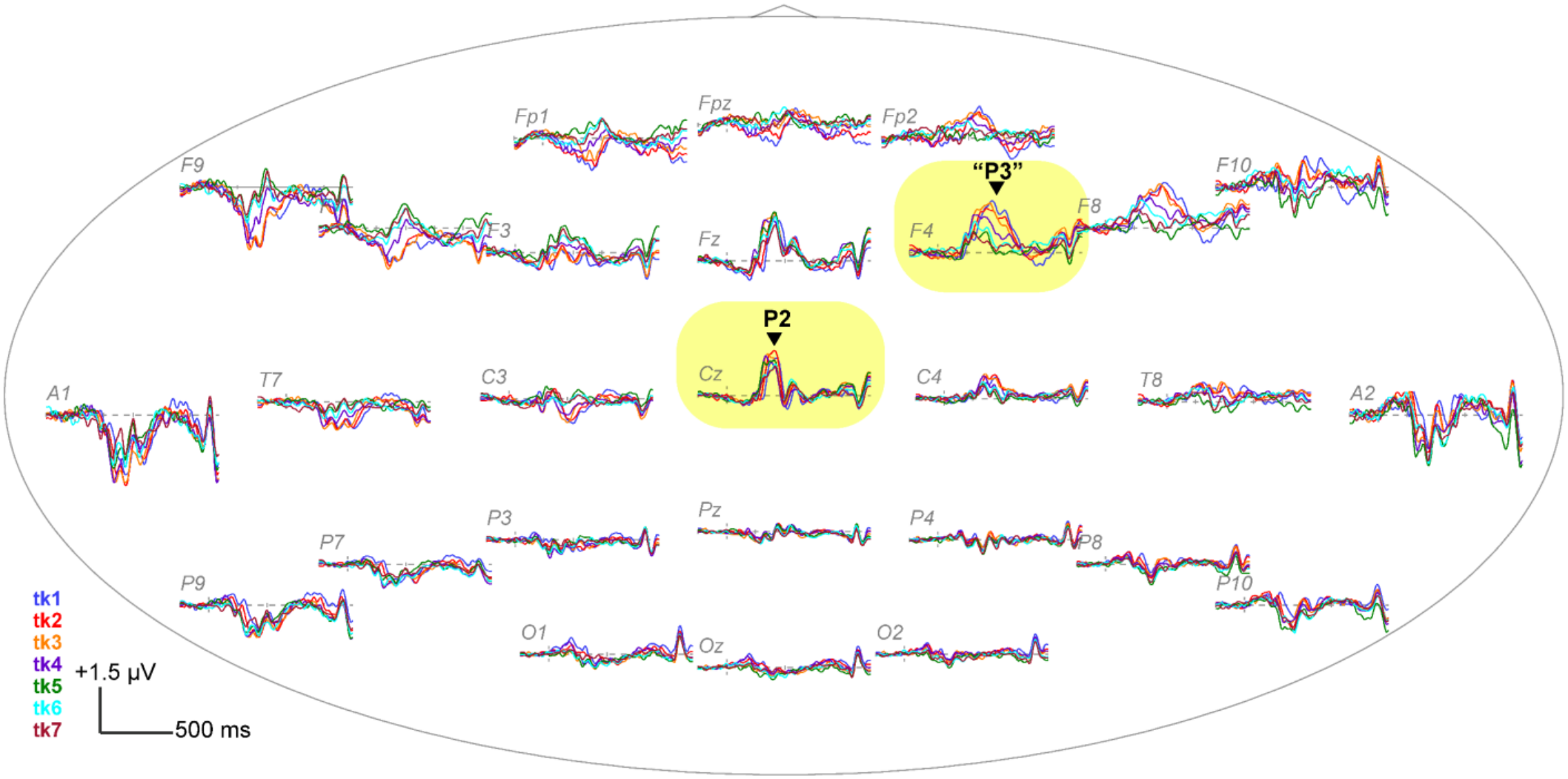
Grand average topographic ERPs to the *Yanny/Laural* speech continuum.▾= early auditory P2 and late cognitive “P3a” waves used in the analysis. Positive voltage is plotted up. Stimulus onset (*t* = 0) is marked with a vertical bar.

**Fig. 4A** shows grand average ERPs across tokens at the fronto-central electrode FCz, highlighting the auditory P2 response generated in the supratemporal plane (i.e., auditory cortex) (Picton et al., 1999). We used linear mixed models to investigate whether P2 amplitude and latency changed across tokens [e.g., P2_amp/lat_ ∼ token + (1|sub)]. We found a main effect of token on P2 amplitude (**Fig. 4B**) [*F*(6, 114) = 3.31, *p* = 0.005, *η*^2^=0.15] and latency (**Fig. 4C**) [*F*(6, 114) = 4.72, *p* = 0.0002, *η*^2^=0.20]. Whereas P2 largely decreased across tokens from 1-7, response latency was shorter for tokens in the middle of the continuum and longest for tokens closer to the endpoints.

**Figure 4.**
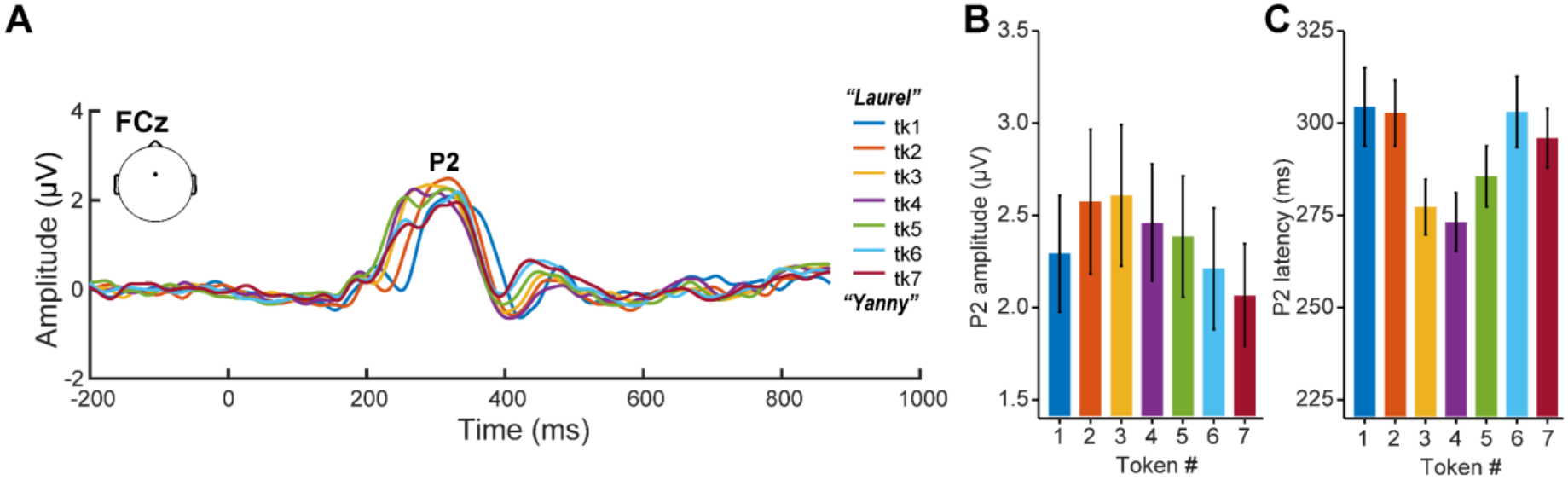
ERPs to the Laurel-Yanny continuum. (**A**) Grand average time-waveforms by token (FCz electrode). P2 (**B**) amplitude and (**C**) latency vary across the continuum. P2 decreases across tokens from 1-7, whereas latency is shorter for tokens near the ambiguous middle of the continuum and longer for tokens closer to the endpoints. Error bars = ±1 s.e.m.

We next assessed whether behavioral threshold predicted P2 amplitude or latency. Specifically, we tested whether there was a token-specific relationship between threshold and P2 and whether a relationship survived when controlling for age, EHF hearing, and music experience [neural measure ∼ token*threshold + age + EHF + music + (1|sub)]. We found labeling threshold predicted P2 amplitude [*F*(1, 15) = 5.28, *p* = 0.036, *η*^2^=0.26] but not latency (*p* = 0.249); listeners with later perceptual flipping thresholds had larger auditory neural responses (**Fig. 5**). There was also an effect of years of music training on both P2 amplitude [*F*(1, 15) = 6.59, *p* = 0.021, *η*^2^=0.31] and latency [*F*(1, 15) = 14.05, *p* = 0.002, *η*^2^=0.48]. Listeners with more extended music training had larger and later P2 responses.

**Figure 5.**
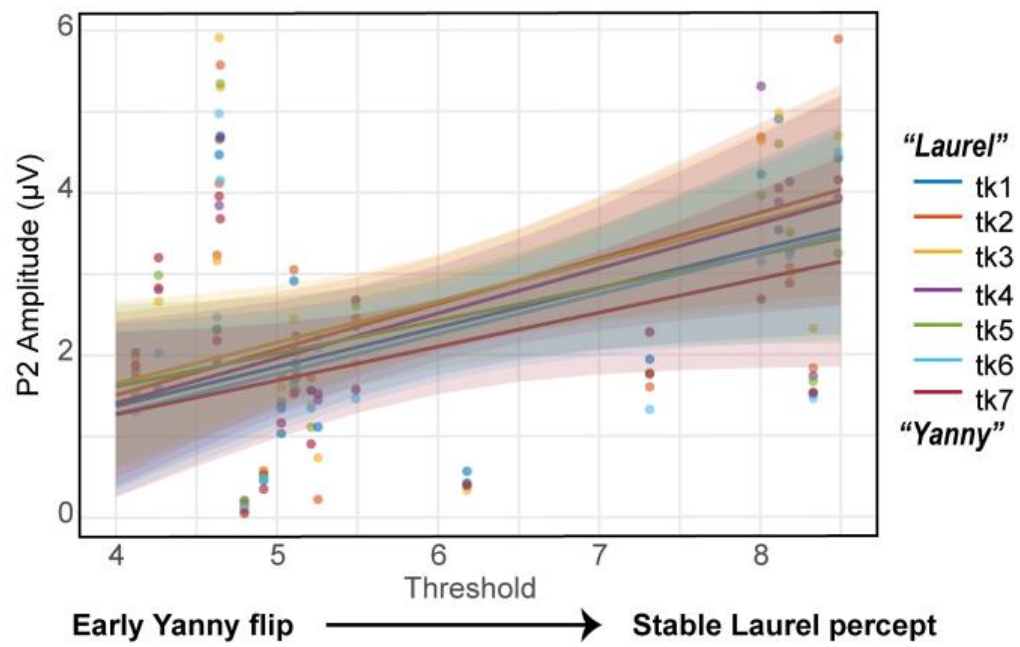
Behavioral flipping threshold predicts P2 amplitude across tokens. Participants with a later perceptual flipping threshold (i.e., more stable Laurel percept) had stronger neural responses in the P2 time window.

We further investigated whether the right-lateralized “P3” deflection over superior frontal cortex similarly scaled with aspects of Laurel-Yanny perception. ERP waveforms highlighting the P3 wave (350-450 ms) are shown in **Fig. 6A**. Neural effects closely paralleled the perceptual RT data (**Fig. 6B**). Laurel-like tokens (e.g., Tk 1-2) produced later and stronger “P3”, whereas Yanny-like stimuli (e.g., Tk 6-7) produced earlier and weaker “P3”. Both brain and behavioral responses showed a categorical pattern of responses, abruptly flipping at the midpoint of the continuum. A repeated measures correlation (Bakdash & Marusich, 2017) confirmed a strong association between behavioral RT responses and “P3” amplitudes at the single-subject level (**Fig. 6C**; r_rm_ = −0.43, *p* < 0.00001, *df* = 119). More robust neural activity of the late “P3” response predicted faster RT labeling speeds of Laurel-Yanny stimuli.

**Figure 6.**
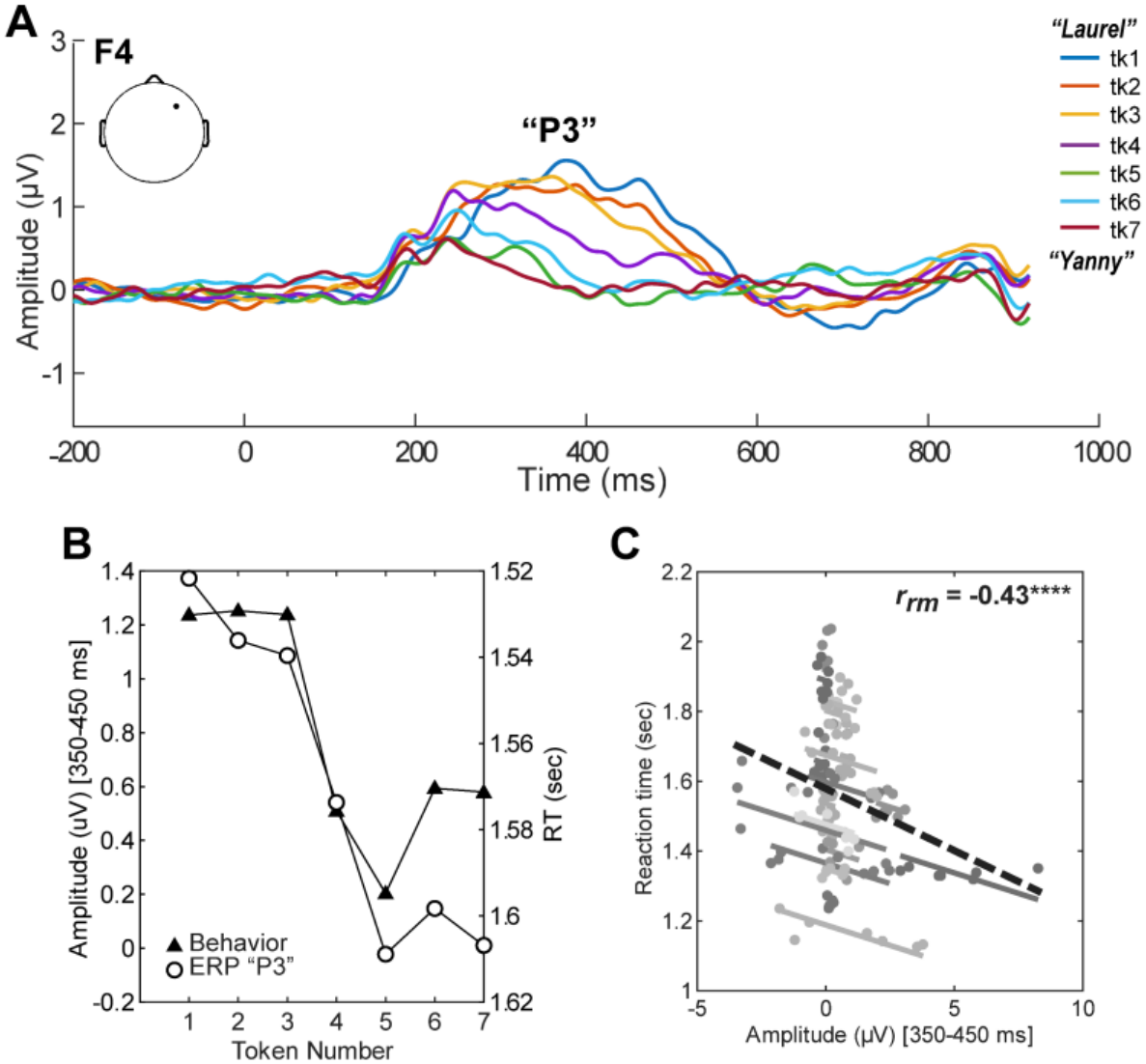
A right-lateralized late positivity “P3” scales with Laurel-Yanny continuum. (**A**) ERP waveforms per token (F4 electrode). Note the systematic decrease in amplitude latency of the “P3” deflection from token 1 (“Laurel”) to 7 (“Yanny”). (**B**) Mean amplitude (350-450 ms) of the ERPs are overlaid with behavioral RT data. The ordinate is plotted in reverse such that longer RTs are down. Both “P3” and RTs show a similar pattern with an abrupt shift between Laurel (Tk 1-2) vs. Yanny (Tk 6-7) stimuli of the continuum. (**C**) Repeated measures correlation (*r_rm_*) (Bakdash & Marusich, 2017). Thin lines = individual subject data across the 7 tokens; solid thick line = significant overall brain-behavior correlation. Stronger late “P3” is associated with faster RT speeds for labeling Laurel-Yanny stimuli. \*\*\*\**p* < 0.0001

## 4. Discussion

We investigated the role of cortical speech coding (ERPs), extended high frequency hearing, and musical training on the perception of the *Yanny/Laurel* illusion (Pressnitzer et al., 2018; Salam & Victor, 2018). Listeners with a more stable “Laurel” percepts (i.e., later perceptual threshold flip) had larger auditory ERP-P2 amplitudes across tokens of the continuum. Further, extended high frequency hearing sensitivity did not relate to listeners’ perception along the continuum, suggesting that perceptual flipping of “Laurel” vs. “Yanny” is not dependent on auditory acuity as often assumed (Pressnitzer et al., 2018; Şahin et al., 2025). Collectively, we find that early auditory-sensory responses occurring within ∼400 ms of sound onset are sufficient to predict listeners’ perceptual reports of the *Yanny/Laurel* auditory illusion.

### 4.1. Cortical ERP amplitudes predict listener’s perceptual flipping in Yanny/Laurel

Prior literature has demonstrated that the P2 wave of the auditory ERPs indexes auditory object formation (Ross et al., 2013), is sensitive to speech categories (Gavin M. Bidelman et al., 2020; Gavin M. Bidelman et al., 2013; Toscano et al., 2018), and reflects individual differences in the behavioral categorization of speech and musical sounds (Bidelman & Lee, 2015; Bidelman & Walker, 2019; Liebenthal et al., 2010; Mankel et al., 2022; Rose Rizzi & Gavin M. Bidelman, 2024; Rizzi et al., 2027). Specifically, listeners who use more fine-grained acoustic detail in their perceptual reports have larger and faster P2 responses localized to left superior temporal gyrus (Rose Rizzi & Gavin M. Bidelman, 2024). Here, we found listeners with a more stable “Laurel” percepts had larger P2 amplitudes. The experimental paradigm used here differs from traditional phoneme categorization experiments which parametrically manipulate a single acoustic feature, such as voice-onset time, to arrive at an acoustic-phonetic continuum. We used word stimuli which were band-pass filtered selectively to promote more “Laurel” to more “Yanny” percepts (Bosker, 2018). While Bosker (2018) demonstrated these stimuli were perceived categorically (i.e., sigmoid-shaped identification curve), they used a 2AFC task, which forces a categorical binary judgement rather than the VAS task used here which allows more fine-grained responding (Apfelbaum et al., 2022). Using a VAS task, we found great variability in how listeners responded, with some having identification curves that suggested they never flipped to perceiving “Yanny” at end of the scale. Many studies have demonstrated that using a VAS for categorization results in greater variability in identification behavior, but listeners typically still show canonical identification curves (e.g., Kapnoula et al., 2021; Kapnoula et al., 2017; Kim et al., 2025; Kim et al., 2026; Rose Rizzi & Gavin M. Bidelman, 2024). Thus, the effect on P2 observed here may be fundamentally different than what has been reported in other categorization experiments given that some listeners did not seem to hear a two-category structure of the continuum using the VAS.

It is possible that larger P2 amplitude reflects more sustained attention for listeners who maintain a more stable perception of “Laurel” across the continuum. Prior literature has shown that P2 amplitudes are influenced by attention (Näätänen & Teder, 1991; Picton & Hillyard, 1974; Price & Bidelman, 2021). While we did not measure effects of attention here, it is possible listeners who maintain a stable percept along the continuum do so by allocating greater attentional resources to hold onto a single percept. The finding of larger amplitude P2 responses is consistent with this early wave being an index of auditory object formation (Gavin M. Bidelman et al., 2013; Ross et al., 2013), with stable Laurel listeners potentially having more fully-formed representations of the stimulus as an auditory object. The amplitude enhancement we observe here is also highly consistent with other speech biasing effects in categorization, where magnitudes of activation in the P2 time window predicted listeners’ susceptibility to the Ganong effect (Gavin M. Bidelman et al., 2021) and perceptual warping in categorization (Carter & Bidelman, 2021).

Our ERP data further revealed that listeners with more extended music training show larger and later P2 responses than listeners with less musical training. This is consistent with prior work showing enhanced auditory categorization (i.e., more discrete identification) and speech ERPs in more musically savvy listeners (Bidelman & Alain, 2015b; Bidelman & Walker, 2019; Bidelman et al., 2014; Mankel et al., 2020). Collectively, the larger auditory P2 we observe both in “musicians” as well as the stable Laurel listeners may reflect a stronger mapping from raw acoustic features to internalized perceptual categories. That is, the prominent P2 in the *Yanny/Laurel* task may index how strongly and persistently the brain commits to a single perceptual interpretation under acoustic uncertainty.

It has also been argued that P2 differences reflect increased exposure or familiarity for auditory stimuli (Ben-David et al., 2011; Bidelman & Walker, 2019; Ross & Tremblay, 2009; Tremblay et al., 2014). Under this interpretation, stimuli near the midpoint of the continuum would elicit weaker neural responses because they are less familiar to the listener. In contrast, we found that higher amplitude and lower latency P2 near the midpoint of the continuum. Moreover, a familiarity interpretation would require that some listeners are more familiar with “Laurel” than “Yanny” sounds which we find implausible. Instead, the P2 modulations observed here suggest a difference in the strength of early acoustic-phonetic mapping process in Laurel compared to Yanny dominate listeners.

We also found categorical like effects that extended beyond the P2 to ∼300-400 ms, in what appeared to be a P3-like deflection. A similar “post-P2” wave has been observed during speech categorization paradigms (Bidelman & Alain, 2015b; G. M. Bidelman et al., 2020; G. M. Bidelman et al., 2013; R. Rizzi & G. M. Bidelman, 2024), which varied with perceptual rather than acoustic classification. The response has typically been observed over posterior regions on the scalp (G. M. Bidelman et al., 2020). Here, this “P3” response was right-lateralized over superior frontal gyrus, suggesting non-auditory generators related to decision rather than auditory perceptual mechanisms. Such late ERPs (>300 ms) localized to frontal brain areas have been shown to scale with listeners’ perceptual hysteresis near a category boundary when classifying speech sound continua (Carter et al., 2022). In the present data, “P3” also showed an abrupt flipping in amplitude and latency characteristics that closely resembled the pattern in listeners’ behavioral RTs. Thus, it is possible that this late deflection may reflect listeners’ binary commitment to either a Laurel or Yanny percept prior to response execution (cf. Bidelman & Alain, 2015a). Indeed, the “P3” response was considerably smaller for “Yanny” compared to “Laurel” stimuli. This mirrors the preponderance of Laurel-dominant listeners in our sample and suggests that hearing out “Yanny” in the illusion is less salient or more perceptually demanding—at least for the present cohort. Whether this wave reflects a late modulation of P2 or a true P3 response is unclear, the latter of which is typically evoked in oddball-type paradigms. This response could represent integration or reconciliation of the input with a memory template (Bidelman & Alain, 2015b) and/or attentional reorienting during stimulus evaluation (Knight et al., 1989). The larger frontal and right hemisphere nature of the late wave may reflect the increased listening demands when attempting to classify perceptually ambiguous speech (Bidelman et al., 2018; Carter & Bidelman, 2021; Song et al., 2020). The response might thus reflect controlled processes covering a widely distributed neural network underlying response decision during auditory categorization (Al-Fahad et al., 2020).

### 4.2. Extended high frequency hearing did not predict perception

Early attempts to explain the *Yanny/Laurel* illusion focused on stimulus acoustics. Higher-frequency stimulus energy (>4000 Hz) tends to promote perception of “Yanny” while lower-frequency energy might promote perception of “Laurel” (Leemann et al., 2022; Pressnitzer et al., 2018) (see Fig. 1). Relatedly, the quality of the audio electroacoustic hardware (e.g., high-fidelity headphones vs. laptop speakers) has been shown to affect Yanny vs. Laurel (and mixed) percepts (Leemann et al., 2022). Previous behavioral studies suggest that the stark split in perception might arise from the degree of high-frequency spectral information available to the listener.

EHFs have been related to many aspects of speech perception (Mishra et al., 2022; Monson et al., 2019). However, where links are observed with EHFs, tasks typically include aspects of *noise-degraded* analyses (Bidelman et al., 2025; Mishra et al., 2022; Monson et al., 2019; Motlagh Zadeh et al., 2019). High frequency speech information is of limited use in quiet (Apoux & Bacon, 2004). We have also shown that EHFs are not related to performance in categorizing simple speech sounds (i.e., CV tokens) (Bidelman et al., 2025). Our findings here largely agree with this previous work.

In the present study, we carefully controlled acoustic delivery and audibility by using high-fidelity headphone transducers (passband >10 kHz) and explicitly documenting EHF audiometry in our participants. We found that EHF thresholds failed to correlate with listeners’ perceptual flipping. This suggests that *Yanny/Laurel* perception across listeners cannot be explained by a mere lack of access to high-frequency portions of the speech signal. Our ERP data agree with notions that the perception of the Laurel-Yanny continuum is not due to their inherent low vs. high-frequency weighting bias (Konodo & Pressnitzer, 2026). We infer that perceptual biasing in the *Yanny/Laurel* illusion is not due to trivial differences in stimulus acoustics or high frequency hearing sensitivity but is a true perceptual correlate of a bistable auditory illusion.

### 4.3. Limitations

There were several limitations of the present study. First, we measured ERP response from electrode-level data. While this allowed us to investigate the strength and timing of how neural responses map to behavior, sensor-level data cannot pinpoint which brain regions are driving perceptual bias for *Yanny/Laurel* (e.g., G. M. Bidelman et al., 2021). Secondly, although our sample is comparable to many neuroimaging studies on EEG and speech categorization, larger samples might allow for detecting more subtle associations or individual differences in *Yanny/Laurel* perception. However, we note our brain-behavior effects were of medium to large effect sizes so sample size is unlikely to be a limiting factor or fundamentally change the direction of effects observed here. Still, future studies with larger, more diverse cohorts using source-level analysis may clarify how top-down vs. sensory factors impact subtle individual differences in the perception of the *Yanny/Laurel* illusion.

## 5. Conclusions

Auditory illusions offer novel ways to understand how lower and higher-level processes interact during auditory perception. We investigated the role of extended high-frequency hearing ability, cortical speech coding, and musical experience on the categorization of the viral *Yanny/Laurel* illusion where listeners hear the exact same short audio clip distinctly as “Laurel” or “Yanny” (Salam & Victor, 2018). Extended high-frequency hearing thresholds did not predict the perceptual midpoint of the continuum. However, early frontocentral auditory P2 magnitudes predicted a more stable Laurel percept across the continuum. This was followed by later, right-lateralized P3-like response that scaled with the speed of decision (RTs) and may reflect listeners’ binary commitment to either a Laurel or Yanny percept before response execution.

Collectively, our findings suggest that cortical electrophysiological responses within ∼400 ms after sound onset drive perception in the *Yanny/Laurel* phenomena via dissociable brain mechanisms that reflect lower-order (sensory-perceptual) and higher-order (decision-based) processing (Binder et al., 2004; Mahmud et al., 2021). Moreover, these neural indices predict perception of the auditory illusion to a greater degree than listener demographics like audibility and musical training.

## Acknowledgements

This work was supported by the National Institute on Deafness and Other Communication Disorders grants R01DC016267 (G.M.B.) and F31DC023124 (R.R.).

